# A fluorogenic probe for rapid detection of antibiotic activity and resistance

**DOI:** 10.64898/2026.12.01.770556

**Authors:** Sepehr Sebghati, Hillary Crandall, Ming Chen Hammond

## Abstract

Rapid and accurate detection of antibiotic resistance is essential for effective treatment of bacterial infections, yet most antimicrobial susceptibility tests rely on culture-based methods that can delay clinical decision-making. Here, we develop a fluorogenic antibiotic susceptibility assay for ciprofloxacin that directly monitors antibiotic-target engagement in live bacteria. The assay uses a fluorogenic ciprofloxacin probe that remains dim until the antibiotic binds its intracellular targets and becomes fluorescent only upon target engagement. Resistance-associated mutations in the target genes reduce probe engagement and fluorescence, allowing discrimination between ciprofloxacin-susceptible and -resistant bacteria within minutes of probe addition. We demonstrate this approach across both gram-positive and gram-negative bacteria, establishing a rapid phenotypic readout of antibiotic activity without prolonged culturing. This strategy provides a novel generalizable platform for rapid, activity-based detection of antibiotic resistance.

## Main Text

Antibiotic resistance is an urgent global health threat, responsible for an estimated 1.27 million deaths worldwide in 2019 (*1*). Rapid diagnostic tools are essential to curb this threat by guiding timely and appropriate therapy, improving patient outcomes, and limiting the spread of resistance through informed stewardship. Yet, current diagnostic methods remain constrained by a trade-off between speed and accuracy.

The gold-standard phenotypic assays measure bacterial growth in the presence of antibiotics, but require pathogen isolation, subculturing, and incubation for 16-24 hours for most pathogens and substantially longer for slow-growing species (*2, 3*). As a result, clinicians initiate empiric therapy before the resistance profile is known, which contributes to poor outcomes, prolonged disease, and the spread of resistance. In contrast, genotypic assays provide faster results, but are restricted to detecting known resistance genes, potentially missing novel or emerging mechanisms. Furthermore, the presence or absence of resistance genes does not always lead to a resistant phenotype (*4*), and high genetic diversity in some pathogens makes designing molecular assays difficult (*5*). Thus, genotypic tests typically require confirmation by slower phenotypic methods, as recommended by the Clinical Laboratory Standards Institute (CLSI) (*2, 6*).

Antimicrobial resistance arises through various mechanisms, including genetic modification of the target, enzymatic modification or degradation of the drug, decreased membrane permeability, and increased drug efflux (*7*). Despite this mechanistic diversity, the common outcome is reduced binding of the antibiotic to its target enzyme, e.g., target engagement, which leads to phenotypic resistance to the clinically prescribed dose of the drug. This convergence suggests a powerful diagnostic strategy: if antibiotic-target interactions could be directly and rapidly quantified in live bacteria, they could serve as a general biomarker of phenotypic susceptibility or resistance.

Here, we introduce a novel fluorogenic probe strategy to directly measure antibiotic target engagement and activity in live bacteria. Using the fluoroquinolone class of antibiotics as a proof of concept, we developed a ciprofloxacin-based probe that fluoresces only upon binding to its enzymatic targets, providing rapid, real-time readout of drug activity. The probe selectively labels the therapeutic targets of ciprofloxacin and distinguishes resistant from susceptible strains in both gram-positive and gram-negative bacteria. This strategy provides the conceptual framework for a rapid activity-based phenotypic susceptibility test that reports on target engagement rather than bacterial growth.

### Probe design

Ciprofloxacin (cipro), a widely prescribed fluoroquinolone used to treat diverse infections including urinary tract and ear infections, inhibits bacterial DNA replication by targeting the essential enzymes DNA gyrase and topoisomerase IV. During DNA replication, these enzymes create a double-stranded break in one DNA segment, pass another segment through the break, and religate the DNA. Cipro binds to the quinolone-binding pocket of these enzymes via hydrogen bonds involving its keto and carboxylic acid groups, while its piperazine ring intercalates into DNA, anchoring the drug within the enzyme-DNA complex (*8*). These interactions stabilize the complex, prevent DNA religation, stall replication, and ultimately lead to cell death (*9*).

To monitor cipro engagement with enzymatic targets, a fluorogenic probe, D-Bn-cipro (Table 1) was used, which we had previously developed to assess ciprofloxacin accumulation in bacteria (*10*). D-Bn-cipro consists of ciprofloxacin linked via a benzyl group to the fluorogenic dye 3,5-difluoro-4-hydroxybenzylidene imidazolinone (DFHBI). Although the original application of the probe did not rely on target binding, key properties of the dye make the probe well-suited for reporting on target engagement: 1) the dye is fluorogenic and its fluorescence is activated when rotational freedom is restricted; 2) it has low intrinsic affinity for cellular components like proteins and nucleic acids (*11*), meaning it is not a general stain and exhibits minimal background fluorescence in cells. We hypothesized that binding of this probe to the enzyme targets of cipro would place the dye in a more constrained local environment, preventing rotational relaxation of the excited state and activating fluorescence. This functional readout would enable direct measurement of antibiotic target engagement in live cells without wash steps, which cannot be achieved with traditional fluorescent antibiotics, such as previously reported fluorescent ciprofloxacin analogs that produce a signal independent of target binding (*12*).

**Table 1.**
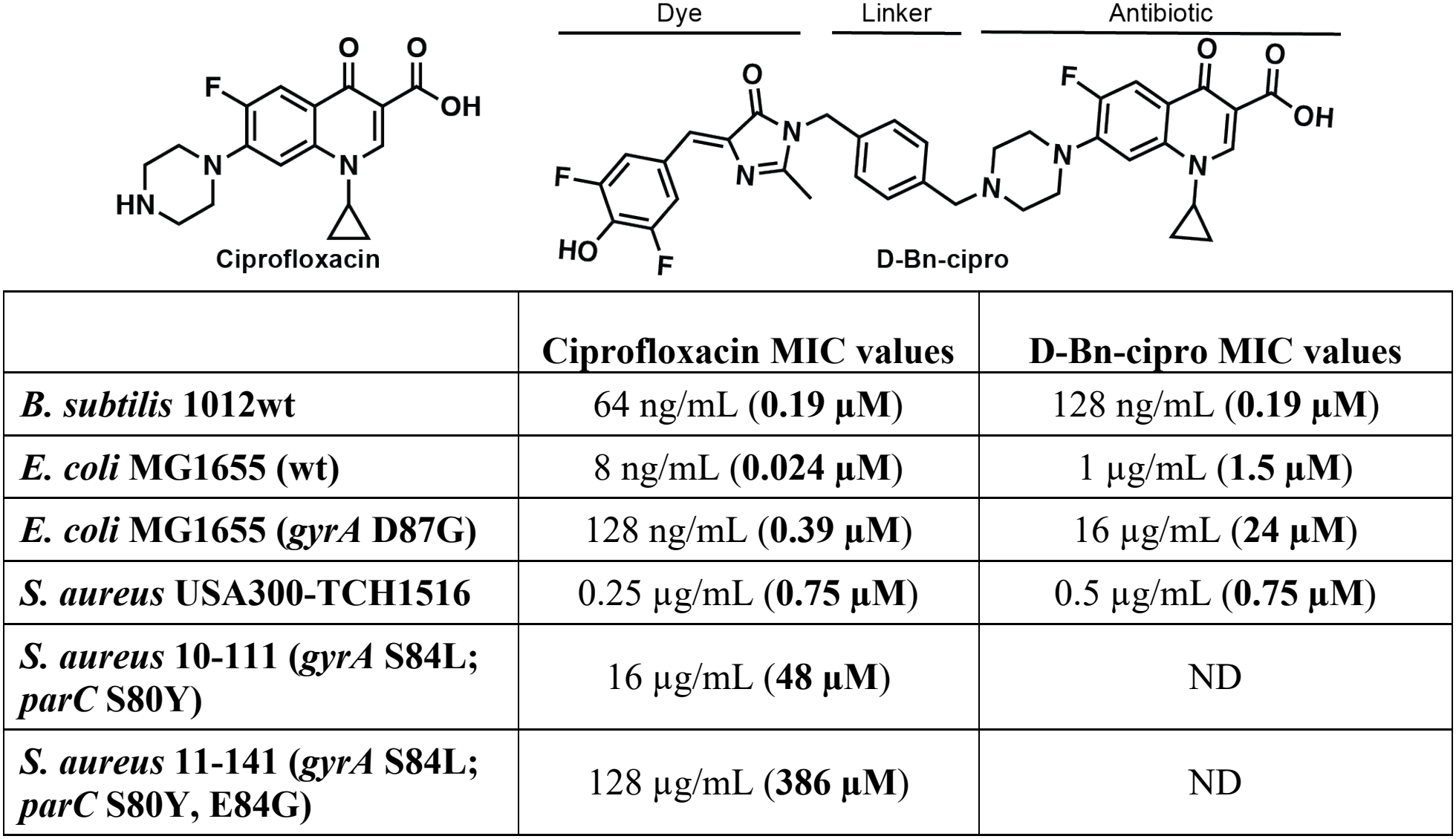
Structures of ciprofloxacin and D-Bn-cipro and their minimum inhibitory concentrations (MIC) against bacterial strains. D-Bn-cipro consists of the antibiotic ciprofloxacin conjugated to the fluorogenic dye DFHBI through a benzyl linker. MICs are determined by broth microdilution assay and are reported in mass per volume units with molar concentrations in parentheses. wt, wild type; ND, not determined.

### Demonstrating probe fluorescence turn-on upon antibiotic target engagement in gram-positive bacteria

In the model gram-positive bacterium *Bacillus subtilis*, D-Bn-cipro exhibited the same minimum inhibitory concentration (MIC) as unmodified cipro (0.19 μM, Table 1), indicating that the probe retains the ability to bind and inhibit enzyme targets. *B. subtilis* cells treated with 5 µM of D-Bn-cipro exhibited a 17-fold increase in fluorescence over untreated cells as measured by flow cytometry, while neither the free dye nor ciprofloxacin showed detectable fluorescence at the same concentration (Fig. 1A, fig. S1A). Notably, the probe remained detectable at concentrations as low as 0.5 µM (fig. S1B), establishing its sensitivity for live-cell measurements.

**Fig. 1.**
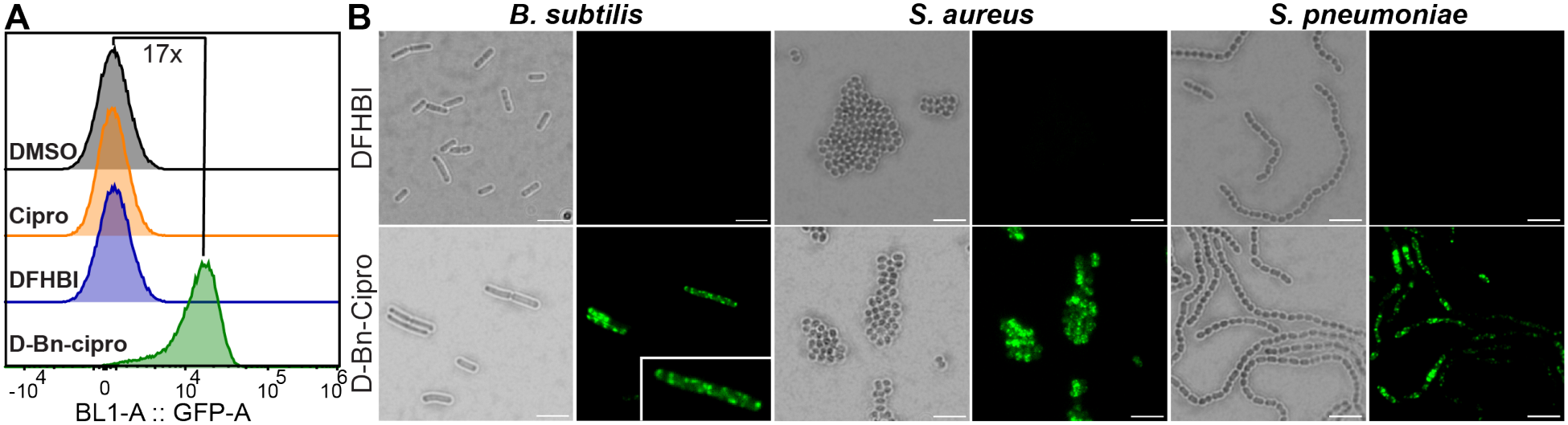
Fluorescence turn-on of D-Bn-cipro in gram-positive bacteria. (**A**) Representative flow cytometry histograms of *B. subtilis* 1012wt cells incubated for 20 min with DMSO (gray), 5 µM ciprofloxacin (orange), 5 µM DFHBI (blue), or 5 µM D-Bn-cipro (green). At least 30,000 events were collected per sample. Histograms are vertically offset for visualization and are representative of three biological replicates shown in fig. S1A. (**B**) Representative brightfield and corresponding fluorescence images of *B. subtilis* 1012wt, *S. aureus* RN1, and *S. pneumoniae* ATCC 49619 incubated for 20 min with 5 µM DFHBI (upper row) or 5 µM D-Bn-cipro (lower row); all samples contained 2.5 µg/mL propidium iodide (PI). Cells were imaged without washing; DFHBI and D-Bn-cipro fluorescence was acquired at 474/518 nm excitation/emission. Corresponding PI-channel images from the same fields of view are shown in fig. S2. The inset shows a close-up of two cells. Scale bars, 5 µm.

Analysis by fluorescence microscopy revealed labeling of distinct intracellular puncta in *B. subtilis, Staphylococcus aureus*, and *Streptococcus pneumoniae* treated with 5 µM of D-Bn-cipro, while no fluorescence was detected with the dye alone (Fig. 1B, fig. S2). Importantly, all microscopy experiments were conducted in live cells with no washing, so the fluorescence of the probe is activated in these puncta but remains dark in other parts of the cell and in the media. In *B. subtilis* with genomically tagged *parC*, the fluorescence of the probe strongly co-localizes with ParC-mKate2, the subunit of topoisomerase IV (Fig. 2A), in analogous puncta. Similar experiments with genomically tagged *gyrA* also showed colocalization (Fig. 2B), but dually tagged cells were found to be non-viable. Analysis of the Pearson’s correlation coefficient for each tagged cell strain showed higher colocalization with topoisomerase IV (r = 0.83) than with DNA gyrase (r = 0.71), which is consistent with the former being the primary target of fluoroquinolones in gram-positive bacteria (*13*). These findings establish that the probe D-Bn-cipro specifically labels intracellular structures corresponding to the enzyme targets of ciprofloxacin without washing.

**Fig. 2.**
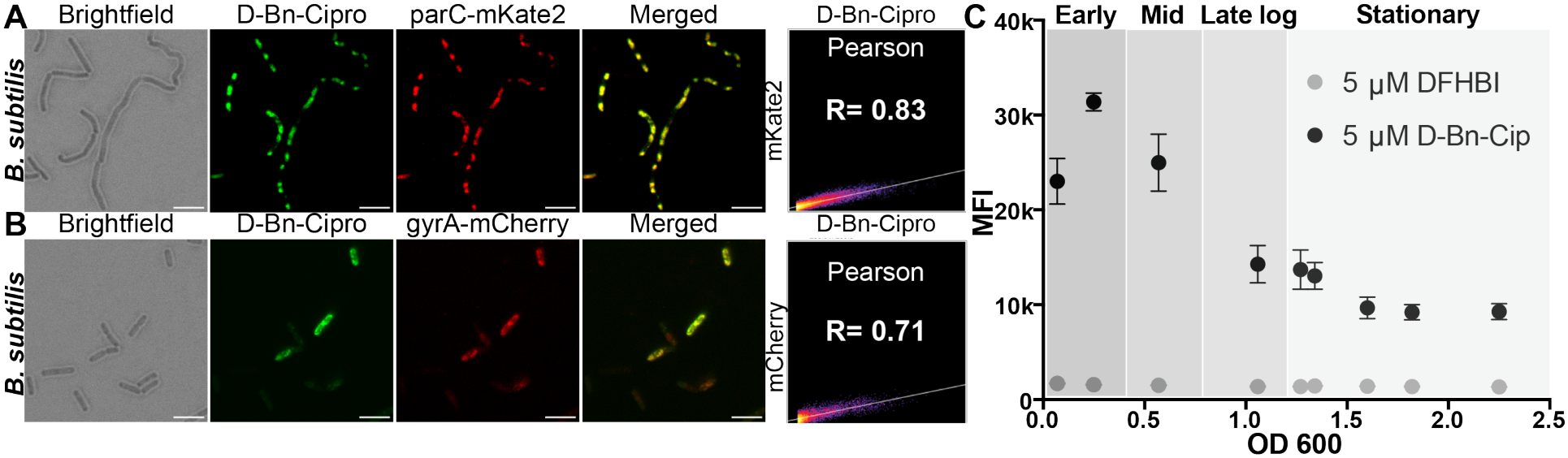
D-Bn-cipro fluorescence activates upon engaging ciprofloxacin targets in live *B. subtilis* cells. Colocalization of 5 µM D-Bn-cipro (green, ex/em 474/518 nm) with (**A**) ParC-mKate2 (red, ex/em 550/565), a subunit of topoisomerase IV, or (**B**) GyrA-mCherry (red, ex/em 550/565), a subunit of DNA gyrase. Brightfield, fluorescence channels, merged images, and fluorograms to measure Pearson correlation coefficients are shown. Imaging conditions, brightness, and contrast were kept consistent between experiments. Scale bars, 5 µm. (**C**) Mean fluorescence intensity (MFI) as a function of OD600 for *B. subtilis* incubated with 5 µM DFHBI (gray) or 5 µM D-Bn-cipro (black). Shaded regions indicate the growth phases shown. Symbols and error bars represent mean ± SD of three independent biological replicates. For each sample, 30,000 events were acquired.

DNA replication activity correlates with the bacterial growth phase, peaking during early exponential growth and declining as cultures approach the stationary phase (*14*). Using flow cytometry to accurately measure single-cell fluorescence with probe addition at different time points, the fluorescence signal tracks with DNA replication activity, peaking at an MFI value of 30,000 during early exponential growth and falling to 9,000 during stationary phase (Fig. 2C). Again, little to no fluorescence was observed with the dye alone. Furthermore, we found that heat inactivation of cells results in a 92% reduction in probe fluorescence relative to live cells (fig. S3), confirming that the signal depends on binding to functional enzymes and showing that there is minimal nonspecific labeling in dead cells. Taken together, these results support that D-Bn-cipro is a direct, sensitive, and target-specific fluorogenic probe that reports on antibiotic engagement with active DNA gyrase and topoisomerase IV in live gram-positive bacteria.

### Overcoming probe permeability issues in gram-negative bacteria

The analysis of the fluorogenic probe was extended to *Escherichia coli*, a gram-negative bacterium that can be both commensal and pathogenic. In *E. coli*, D-Bn-cipro exhibited a large loss in potency (63-fold increase in MIC) relative to cipro (Table 1). This effect can be attributed to either decreased enzyme target engagement or decreased cellular permeability/accumulation of the probe, or a combination of both factors.

*In vitro* inhibition assays of *E. coli* DNA gyrase, the primary fluoroquinolone target in gram-negative bacteria (*15, 16*), revealed that the estimated IC_50_ of D-Bn-cipro was approximately 13-fold higher than that of cipro (fig. S4). This difference only partially accounts for the increased MIC observed in *E. coli* and suggests that reduced cellular permeability may contribute more to the decreased potency. Compared to cipro, D-Bn-cipro has increased molecular size and altered net charge, which may affect its ability to traverse outer membrane porins that serve as the primary route of ciprofloxacin entry in gram-negative bacteria (*17*–*20*).

Accordingly, we found that cells treated with D-Bn-cipro exhibited little to no fluorescence, whereas co-incubating cells with D-Bn-cipro and an outer membrane permeabilizing agent, polymyxin B (PMB), resulted in a 13.5-fold increase in fluorescence, as measured by flow cytometry and microscopy (Fig. 3A, Movie S1). Because PMB has antimicrobial activity, propidium iodide-positive cells were excluded from the flow cytometry analyses (fig S5). Two PMB analogs, polymyxin B nonapeptide (PMBN) and SPR741, which lack the hydrophobic tail of PMB and have attenuated membrane-disrupting activity, failed to enhance probe uptake (fig. S6A, B) (*21, 22*). To ensure consistent uptake, PMB concentrations were optimized (fig. S6C). Under these conditions, the fluorescence signal reached saturation within 20 min of co-incubation with probe and PMB (Fig. 3B), demonstrating that the probe can rapidly report on ciprofloxacin entry and activity. D-Bn-cipro also was detectable at concentrations as low as 0.5 µM in the presence of PMB (fig. S6D), similar to its lower limit of detection in *B. subtilis*.

**Fig. 3.**
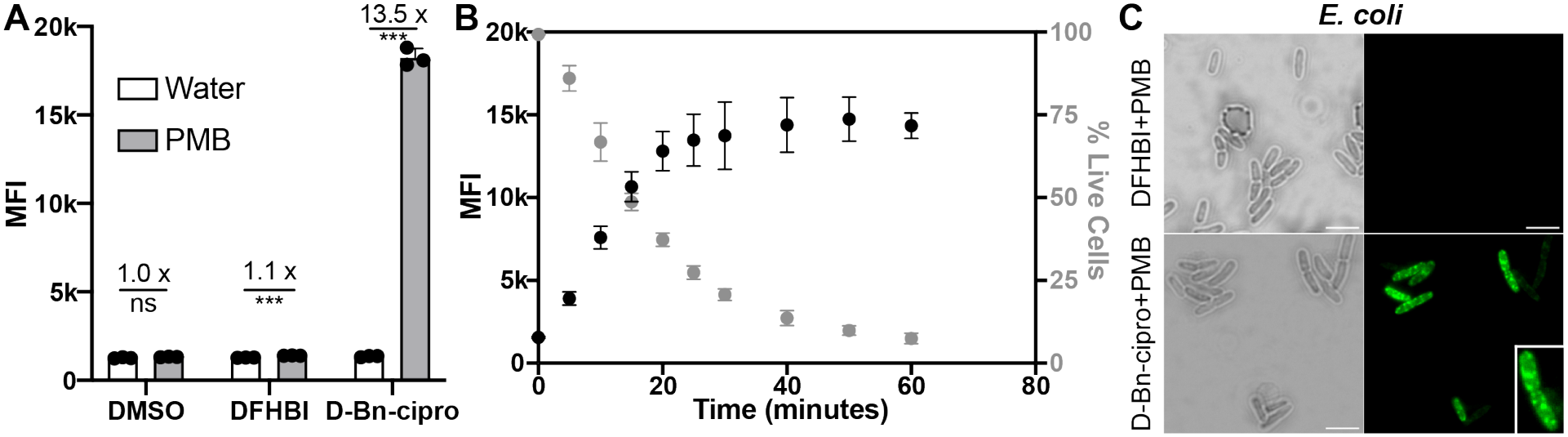
Improving probe permeability in *E. coli*. (**A**) Mean fluorescence intensity (MFI) from flow cytometry experiments of *E. coli* MG1655 incubated with DMSO, 5 µM DFHBI, or 5 µM D-Bn-cipro, in the absence (white) or presence of 10 µg/mL PMB (gray). Two-tailed unpaired *t*-tests: ns P > 0.05; *** P ≤ 0.001. (**B**) Time course of D-Bn-cipro fluorescence and cell viability in *E. coli* MG1655 treated with 5 µM D-Bn-cipro and 10 µg/mL PMB in the presence of 2.5 µg/mL of propidium iodide. Black symbols and the left axis show MFI values, gray symbols and the right axis show the percentage of live cells. In A and B, symbols or bars and error bars show mean ± SD of three biological replicates; 30,000 events were acquired per sample. (**C**) Representative brightfield and fluorescence images of *E. coli* MG1655 in a CellASIC microfluidic plate after a 20 min incubation with 5 µM DFHBI plus 10µg/mL PMB (upper row) or 5 µM D-Bn-cipro plus 10 µg/mL PMB (lower row). Fluorescence was acquired at 474/518 nm excitation/emission. Imaging conditions, brightness, and contrast were kept consistent between experiments. Scale bars, 5 µm.

Fluorescence microscopy of cells co-treated with D-Bn-cipro and PMB revealed labeling of intracellular puncta, while DFHBI and PMB produced no signal (Fig. 3C). As in *B. subtilis*, D-Bn-cipro fluorescence in *E. coli* cultures treated with PMB peaked during early exponential growth and decreased as cultures approached the stationary phase (fig. S7A), reflecting target engagement proportional to cellular replication activity. To verify that fluorescence depended on active enzyme targets, we repeated the heat inactivation assay with *E. coli*. These cells showed a 74% reduction in fluorescence compared to live cells (fig. S7B), again supporting that probe activation requires functional targets.

### Assessing antibiotic resistance through genetic modification of enzyme targets

Serial passage in ciprofloxacin selected for *E. coli* mutants harboring the D87G mutation in *gyrA*, a mutation previously observed in resistant clinical isolates from urinary tract infections (*23*). This strain displayed a 16-fold increase in MIC for both cipro and D-Bn-cipro (Table 1), which further supports that the probe binds the same enzyme target as the antibiotic in cells. Notably, despite this substantial increase in MIC, the mutant is still classified as ciprofloxacin-susceptible under current CLSI breakpoints (*24*).

Flow cytometry experiments in the presence of PMB showed lower D-Bn-cipro fluorescence in the *gyrA* D87G mutant relative to wild-type (−20%, fig. S8A). However, achieving statistical significance initially required ten biological replicates because cultures were not synchronized for replication phase. Because ciprofloxacin targets the gyrase-DNA complex, probe signal depends on the number of active replication forks and is therefore sensitive to single-cell variability in replication phase. To account for this variation, we stained cells with Hoechst 33342, a membrane-permeable blue fluorescent DNA stain that has been used as a proxy for the replication phase (*25, 26*), and binned cells by Hoechst fluorescence so as to compare cells at similar replication phases. Without binning by Hoechst fluorescence, D-Bn-cipro fluorescence did not differ significantly between wild-type and *gyrA* D87G mutant in three independent cultures. However, after binning by Hoechst fluorescence, the mutant showed significantly lower D-Bn-cipro fluorescence in each of the bins, except the two bins with lowest and highest Hoechst signal, respectively (Fig. 4A, fig. S8B, fig. S9). These results show that accounting for cell-to-cell variation in replication phase can reveal differences in probe signal caused by resistance-associated target site mutations in *E. coli*, despite the MIC of the mutant remaining below clinical resistance breakpoints.

**Fig. 4.**
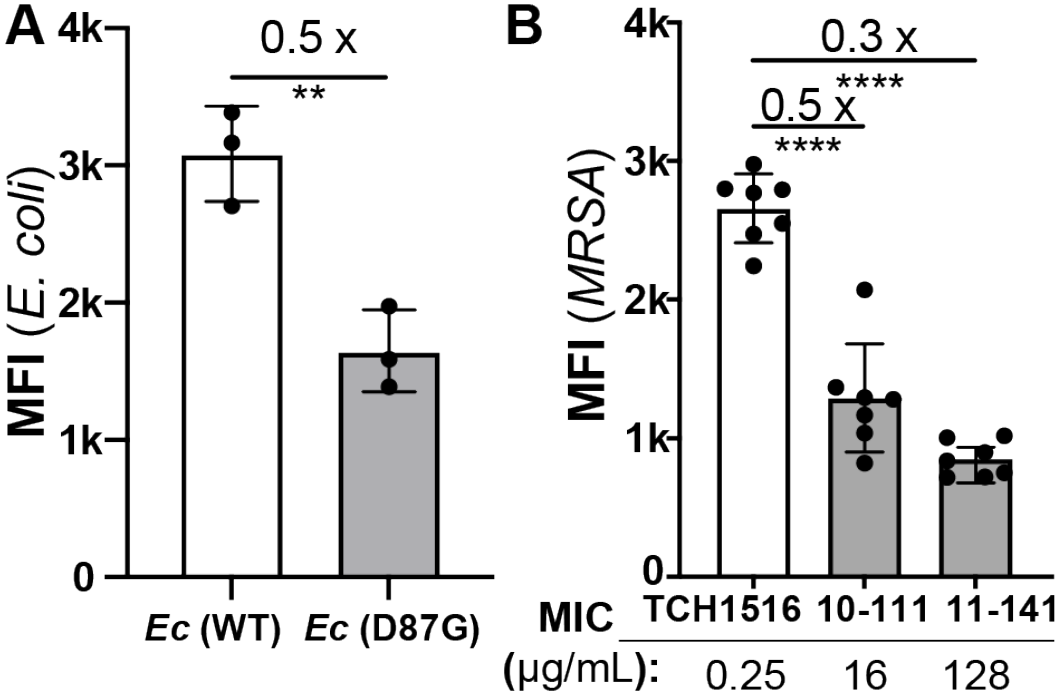
Antibiotic susceptibility assays in *E. coli* and MRSA. (**A**) MFI values of wild-type *E. coli* MG1655 (white) and *gyrA* D87G mutant (gray) following staining with Hoechst 33342 (5 µg/mL) and treatment with 5 µM D-Bn-cipro and 10 µg/mL PMB. Data from the 2,000-4,000 unit Hoechst fluorescence bins are displayed; the remaining analyzed bins are shown in fig. S6. (**B**) MFI values of the MRSA reference strain TCH1516 (white) and clinical isolates 10-111 and 11-141 (gray) after 20 min incubation with 5 µM D-Bn-cipro. Isolate 10-111 carries *gyrA* S84L; *parC* S80Y; isolate 11-141 carries *gyrA* S84L; *parC* S80Y, E84G. MIC values for ciprofloxacin (µg/mL) are indicated below the strain names. Bars and error bars show mean ± SD; symbols show independent biological replicates (*n* = 3 for A; *n* = 7 for B). At least 30,000 events were collected per sample and MFI value was calculated after gating out propidium iodide-positive (dead) cells. Numbers above brackets report the mean MFI fold change. Statistical significance is analyzed using a two-tailed unpaired *t*-test: ** P ≤ 0.01; **** P ≤ 0.0001.

To test whether D-Bn-cipro could detect resistance in clinically relevant gram-positive bacteria, we tested two methicillin-resistant *S. aureus* (MRSA) clinical isolates (10-111, 11-141) that harbor resistance mutations in *parC* and *gyrA*, as well as *S. aureus* USA300-TCH1516, a fluoroquinolone-susceptible MRSA reference strain (*27*). Ciprofloxacin MIC values for TCH1516, 10-111, and 11-141 are 0.25 µg/mL, 16 µg/mL, and 128 µg/mL, respectively (Table 1). Notably, D-Bn-cipro showed the same MIC in molar units as cipro in TCH1516, indicating the probe can bind and inhibit ciprofloxacin targets in *S. aureus*. Across this small panel of strains, D-Bn-cipro fluorescence was inversely correlated to the ciprofloxacin MIC value (Fig. 4B), which corresponds to the probe reading out less target engagement by the antibiotic for strains with higher MIC values. Taken together, these results show that D-Bn-cipro can detect clinically relevant target-site mutations in both gram-negative and gram-positive bacteria after 20 min incubation in a mix-and-measure assay format, highlighting its potential for rapid phenotypic susceptibility testing.

## Discussion

In this study, we developed a fluorogenic ciprofloxacin probe, D-Bn-cipro, that fluoresces only upon binding to its enzymatic targets in live bacteria. The probe retains antibiotic activity in gram-positive species, colocalizes specifically with DNA gyrase and topoisomerase IV, and its signal correlates with DNA replication activity and is lost in heat-killed cells. Together, these results establish that fluorescence activation of the probe reports on target engagement in live bacterial cells. In gram-negative bacteria, probe activity required outer membrane permeabilization but otherwise recapitulated the observations in gram-positive bacteria. Finally, the probe detected reduced target engagement arising from clinically relevant target-site mutations in both *E. coli* and MRSA, with signal being inversely correlated to ciprofloxacin MIC.

Fluorescent antibiotics have been widely developed and used over the years to study drug uptake, accumulation, and efflux in bacteria (*12, 28*–*30*). However, these probes have a fundamental limitation: the dyes fluoresce constitutively, meaning that signal is observed regardless of whether the antibiotic is free or bound to its target, so the signal cannot be directly linked to drug activity. As a result, while such probes have been useful for studying antibiotic accumulation and efflux pump function, they cannot report on resistance mechanisms that act at the target level, such as point mutations in DNA gyrase or topoisomerase IV. In addition, fluorescence independent of target binding necessitates wash steps to reduce background fluorescence, which can alter localization and binding equilibria, prevent real-time monitoring, and reduce signal accuracy. In contrast, a fluorogenic antibiotic probe links fluorescence signal to antibiotic-target engagement through a proximity-activated design, which represents a conceptual advance over traditional fluorescent antibiotics: the probe remains dim when not bound, eliminating the need for wash steps and providing real-time quantitative readout of antibiotic activity in live bacteria.

By converting the invisible molecular event of antibiotic-target binding into a measurable fluorescent signal, D-Bn-cipro has broad potential applications in both fundamental research and translational settings. Probe colocalization with tagged gyrase and topoisomerase IV indicates that it can be used to visualize where and when a drug engages its target within live cells, providing a tool to study antibiotic mode of action and resistance mechanisms. The correlation of probe fluorescence with replication activity further suggests that D-Bn-cipro can be applied to dynamically track the activity of DNA gyrase and topoisomerase IV during the cell cycle. This positions the probe as a potential tool for studying bacterial DNA replication, enzyme activity, and cell division, in addition to antibiotic activity and resistance.

Translationally, as proof of concept, D-Bn-cipro was shown to report on antibiotic resistance through a direct, activity-based readout. Unlike genotypic tests, which infer susceptibility from the presence of known genetic markers, this approach directly measures phenotypic resistance, regardless of the underlying genetic cause. Notably, the same fluorogenic probe was able to be applied to diverse pathogens, and its fluorescent signal reported on resistance-associated target mutations to both DNA gyrase and topoisomerase IV.

Compared to conventional growth-based phenotypic assays, our activity-based phenotypic assay significantly shortens turnaround time. Resistance can be distinguished within 20 min of probe addition, shortening diagnostic time by more than 14 hours compared to gold-standard culture-based tests. Such acceleration could help shift clinical decision-making from empiric therapy toward informed antibiotic selection. Promisingly, the fluorescence signal was inversely correlated to ciprofloxacin MIC in MRSA clinical isolates. Further studies with a larger clinical isolate panel will be needed to determine whether a relationship between fluorescence signal and MIC value could be established across diverse strains.

Several aspects of the platform will need to be addressed to move toward a clinically deployable susceptibility assay. First, in gram-negative species, probe entry currently requires co-treatment with an outer membrane permeabilizing agent such as PMB. Next-generation probes with improved intrinsic permeability, or alternative permeabilization strategies, will be needed to broaden the applicability for gram-negative pathogens. Second, because probe signal depends on the number of active replication forks, it is sensitive to cell-to-cell heterogeneity in replication phase. Resolving resistance-associated fluorescence differences currently requires normalization strategies, such as Hoechst-based binning, or larger numbers of replicates. Reducing this dependence, whether through more sensitive probes, alternative normalization markers, or standardized culture conditions that synchronize replication state, will be important for reliable measurements.

While this study focused on ciprofloxacin as a proof of concept, the proximity-activated fluorogenic probe concept represents a broadly generalizable framework. Fluoroquinolones generally exhibit a well-established class effect (*31*), meaning reduced susceptibility to one fluoroquinolone typically predicts reduced susceptibility across the entire class. D-Bn-cipro may therefore also inform on resistance to other clinically prescribed fluoroquinolones, pending direct validation. More broadly, the underlying design principle, linking fluorogenic dye activation to drug-target engagement, is not specific to DNA gyrase or topoisomerase IV and could in principle be extended to other antibiotic classes and their respective targets. Efforts are currently underway to apply this strategy across drug classes. If successful, this approach could enable rapid, same-day susceptibility testing for a broad range of antibiotics and have broad diagnostic applications.

## Acknowledgments

The following reagent was provided by the Network on Antimicrobial Resistance in *Staphylococcus aureus* (NARSA) for distribution by BEI Resources, NIAID, NIH: *Staphylococcus aureus*, Strain RN1, NR-45904. The following reagent was obtained through BEI Resources, NIAID, NIH: *Staphylococcus aureus*, Strain TCH1516, NR-10133.

## Funding

This study was supported by the National Institutes of Health grants R01GM124589 and R01AI203665.

## Author contributions

Conceptualization, Methodology, Formal analysis, Visualization, Writing-original draft: SS, MCH

Writing – review & editing: SS, HC, MCH Investigation: SS

Resources: HC

Funding acquisition, Supervision: MCH

## Competing interests

The authors have filed a patent application related to the content of this manuscript.

## Data and materials availability

All data are available in the main text or the supplementary materials.

## Supplementary Materials

Materials and Methods Figs. S1 to S6

Tables S1 to S2

References (*32-33*) Movie S1

## References and Notes

1. Antimicrobial Resistance Collaborators, Global burden of bacterial antimicrobial resistance in 2019: a systematic analysis. Lancet 399, 629–655 (2022).

2. C.-A. D. Burnham, J. Leeds, P. Nordmann, J. O’Grady, J. Patel, Diagnosing antimicrobial resistance. Nat. Rev. Microbiol. 15, 697–703 (2017).

3. N. Kadeřábková, A. J. S. Mahmood, D. A. I. Mavridou, Antibiotic susceptibility testing using minimum inhibitory concentration (MIC) assays. npj Antimicrobials and Resistance 2, 37 (2024).

4. J. Hassall, C. Coxon, V. C. Patel, S. D. Goldenberg, C. Sergaki, Limitations of current techniques in clinical antimicrobial resistance diagnosis: examples and future prospects. npj Antimicrobials and Resistance 2, 16 (2024).

5. S. Lipworth, D. Crook, A. S. Walker, T. Peto, N. Stoesser, Exploring uncatalogued genetic variation in antimicrobial resistance gene families in Escherichia coli: an observational analysis. Lancet Microbe 5, 100913 (2024).

6. “Methods for Antimicrobial Susceptibility Testing of Anaerobic Bacteria; Approved Standard” (2012).

7. E. M. Darby, E. Trampari, P. Siasat, M. S. Gaya, I. Alav, M. A. Webber, J. M. A. Blair, Molecular mechanisms of antibiotic resistance revisited. Nat. Rev. Microbiol. 21, 280–295 (2023).

8. K. J. Aldred, R. J. Kerns, N. Osheroff, Mechanism of Quinolone Action and Resistance. Biochemistry 53, 1565–1574 (2014).

9. J. A. Collins, A. A. Oviatt, P. F. Chan, N. Osheroff, Target-Mediated Fluoroquinolone Resistance in Neisseria gonorrhoeae : Actions of Ciprofloxacin against Gyrase and Topoisomerase IV. ACS Infect. Dis. 10, 1351–1360 (2024).

10. S. O. Squire, S. Sebghati, M. C. Hammond, Cytoplasmic Accumulation and Permeability of Antibiotics in Gram Positive and Gram Negative Bacteria Visualized in Real-Time via a Fluorogenic Tagging Strategy. ACS Chem. Biol. 19, 3–8 (2024).

11. J. S. Paige, K. Y. Wu, S. R. Jaffrey, RNA mimics of green fluorescent protein. Science (1979). 333 (2011).

12. M. R. L. Stone, M. Masi, W. Phetsang, J. M. Pagès, M. A. Cooper, M. A. T. Blaskovich, Fluoroquinolone-derived fluorescent probes for studies of bacterial penetration and efflux. Medchemcomm 10 (2019).

13. D. C. Hooper, Mechanisms of Action and Resistance of Older and Newer Fluoroquinolones. Clinical Infectious Diseases 31, S24–S28 (2000).

14. T. Akerlund, K. Nordström, R. Bernander, Analysis of cell size and DNA content in exponentially growing and stationary-phase batch cultures of Escherichia coli. J. Bacteriol. 177, 6791–7 (1995).

15. L. Kherroubi, J. Bacon, K. M. Rahman, Navigating fluoroquinolone resistance in Gram-negative bacteria: a comprehensive evaluation. JAC. Antimicrob. Resist. 6, dlae127 (2024).

16. X. S. Pan, J. Ambler, S. Mehtar, L. M. Fisher, Involvement of topoisomerase IV and DNA gyrase as ciprofloxacin targets in Streptococcus pneumoniae. Antimicrob. Agents Chemother. 40, 2321–6 (1996).

17. D. Saxena, R. Maitra, R. Bormon, M. Czekanska, J. Meiers, A. Titz, S. Verma, S. Chopra, Tackling the outer membrane: facilitating compound entry into Gram-negative bacterial pathogens. npj antimicrobials and resistance 1, 17 (2023).

18. J. Vergalli, I. V. Bodrenko, M. Masi, L. Moynié, S. Acosta-Gutiérrez, J. H. Naismith, A. Davin-Regli, M. Ceccarelli, B. van den Berg, M. Winterhalter, J.-M. Pagès, Porins and small-molecule translocation across the outer membrane of Gram-negative bacteria. Nat. Rev. Microbiol. 18, 164–176 (2020).

19. L. Vinué, M. A. Corcoran, D. C. Hooper, G. A. Jacoby, Mutations That Enhance the Ciprofloxacin Resistance of Escherichia coli with qnrA1. Antimicrob. Agents Chemother. 60, 1537–45 (2015).

20. R. Kishii, M. Takei, Relationship between the expression of ompF and quinolone resistance in Escherichia coli. J. Infect. Chemother. 15, 361–6 (2009).

21. S. French, M. Farha, M. J. Ellis, Z. Sameer, J.-P. Côté, N. Cotroneo, T. Lister, A. Rubio, E. D. Brown, Potentiation of Antibiotics against Gram-Negative Bacteria by Polymyxin B Analogue SPR741 from Unique Perturbation of the Outer Membrane. ACS Infect. Dis. 6, 1405–1412 (2020).

22. R. Daugelavicius, E. Bakiene, D. H. Bamford, Stages of polymyxin B interaction with the Escherichia coli cell envelope. Antimicrob. Agents Chemother. 44, 2969–78 (2000).

23. Q. Zeng, S. Xiao, F. Gu, W. He, Q. Xie, F. Yu, L. Han, Antimicrobial Resistance and Molecular Epidemiology of Uropathogenic Escherichia coli Isolated From Female Patients in Shanghai, China. Front. Cell. Infect. Microbiol. 11, 653983 (2021).

24. A. J.. Mathers, CLSI M100TM : Performance Standards for Antimicrobial Susceptibility Testing (Clinical and Laboratory Standards Institute, 2026).

25. A. M. Murawski, M. P. Brynildsen, Ploidy is an important determinant of fluoroquinolone persister survival. Curr. Biol. 31, 2039–2050.e7 (2021).

26. S. Müller, Modes of cytometric bacterial DNA pattern: a tool for pursuing growth. Cell Prolif. 40, 621–39 (2007).

27. M. T. Alam, T. D. Read, R. A. Petit, S. Boyle-Vavra, L. G. Miller, S. J. Eells, R. S. Daum, M. Z. David, Transmission and microevolution of USA300 MRSA in U.S. households: evidence from whole-genome sequencing. mBio 6, e00054 (2015).

28. M. Sabeti Azad, M. Okuda, M. Cyrenne, M. Bourge, M. P. Heck, S. Yoshizawa, D. Fourmy, Fluorescent Aminoglycoside Antibiotics and Methods for Accurately Monitoring Uptake by Bacteria. ACS Infect. Dis. 6 (2020).

29. W. Phetsang, R. Pelingon, M. S. Butler, S. Kc, M. E. Pitt, G. Kaeslin, M. A. Cooper, M. A. T. Blaskovich, Fluorescent Trimethoprim Conjugate Probes to Assess Drug Accumulation in Wild Type and Mutant Escherichia coli. ACS Infect. Dis. 2 (2016).

30. W. Phetsang, M. A. T. Blaskovich, M. S. Butler, J. X. Huang, J. Zuegg, S. K. Mamidyala, S. Ramu, A. M. Kavanagh, M. A. Cooper, An azido-oxazolidinone antibiotic for live bacterial cell imaging and generation of antibiotic variants. Bioorg. Med. Chem. 22, 4490–8 (2014).

31. L. Becnel Boyd, M. J. Maynard, S. K. Morgan-Linnell, L. B. Horton, R. Sucgang, R. J. Hamill, J. R. Jimenez, J. Versalovic, D. Steffen, L. Zechiedrich, Relationships among Ciprofloxacin, Gatifloxacin, Levofloxacin, and Norfloxacin MICs for Fluoroquinolone-Resistant Escherichia coli Clinical Isolates. Antimicrob. Agents Chemother. 53, 229–234 (2009).

32. F. H. Cahn, M. S. Fox, Fractionation of transformable bacteria from competent cultures of Bacillus subtilis on renografin gradients. J. Bacteriol. 95, 867–75 (1968).

33. I. Wiegand, K. Hilpert, R. E. W. Hancock, Agar and broth dilution methods to determine the minimal inhibitory concentration (MIC) of antimicrobial substances. Nat. Protoc. 3, 163–175 (2008).

