## Supplementary Materials for "A fluorogenic probe for rapid detection of antibiotic activity and resistance"

Corresponding author: ming.hammond@utah.edu


**The PDF file includes:**

Materials and Methods
Figs. S1 to S6
Tables S1 to S3
References

**Other Supplementary Materials for this manuscript include the following:**

Movie S1

### Materials and Methods

#### Reagents and probe preparation

D-Bn-cipro was synthesized as previously described (*10*). Ciprofloxacin hydrochloride monohydrate (TCI America), polymyxin B sulfate (Sigma), polymyxin B nonapeptide hydrochloride (Sigma), SPR741 acetate (MedChemExpress), DFHBI (Lucerna), Hoechst 33342 (Sigma), and propidium iodide (ThermoFisher) were obtained from the indicated suppliers and were used without further purification.

Stock solutions of DFHBI and D-Bn-cipro were prepared in DMSO at 50x the desired final concentration for each experiment and stored at -20 °C. Immediately before use, the appropriate stock solution was added directly to the cell suspension in 1x PBS. For flow cytometry experiments, DMSO controls received an equivalent volume of DMSO; the final DMSO concentration was 2%.

#### Bacterial strains and culture conditions

The bacterial strains used in this study are listed in Table S1. Strains were maintained as glycerol stocks at -80 °C. Unless otherwise stated, *B. subtilis* and *E. coli* strains were grown in lysogeny broth (LB) at 37 °C with shaking at 250 rpm. *S. aureus* strains were grown in tryptic soy broth (TSB) at 37 °C with shaking at 200 rpm. *S. pneumoniae* was grown statically in TSB media supplemented with 0.1% choline at 37 °C in a 5% $CO_2$ atmosphere. For each experiment, overnight cultures were diluted into fresh medium as described in the applicable procedures below and grown to the indicated OD600 values.

#### Construction of fluorescently tagged *B. subtilis* strains

Plasmid pSG1186 (Bacillus Genetic Stock Center; ECE157), an integrative plasmid containing an enhanced cyan fluorescent protein (ECFP) coding sequence, was used to construct vectors for C-terminal fluorescent tagging of the endogenous *parC* and *gyrA* loci in *B. subtilis* 1012wt. To generate pSG1186-parC-mKate2, a 222-bp fragment corresponding to the 3’ end of the *parC* coding sequence excluding the native stop codon (nucleotides 6240-6461 of GenBank accession AF024713) was amplified by colony PCR from *B. subtilis* 1012wt using primers 1 and 2. The *mKate2* coding sequence was amplified from a laboratory plasmid using primers 3 and 4, and the pSG1186 backbone was PCR-linearized using primers 5 and 6. The three fragments were assembled by Gibson assembly to generate pSG1186-*parC*-mKate2. The primers introduced homology regions required for assembly and an 18-nt sequence encoding a GGSGGS linker between *parC* and *mKate2*.

Similarly, pSG1186-gyrA-mCherry was generated by Gibson assembly of three fragments: a 228-bp fragment corresponding to the 3’ end of the *gyrA* coding sequence excluding the native stop codon (nucleotides 10004-10231 of GenBank accession X02369), amplified from *B. subtilis* 1012wt by colony PCR using primers 7 and 8; the *mCherry* coding sequence amplified from a laboratory plasmid using primers 9 and 10; and the pSG1186 backbone PCR-linearized using primers 11 and 12. The primers introduced the homology regions required for assembly and the GGSGGS linker coding sequence between *gyrA* and *mCherry*. Plasmid constructs were verified by whole-plasmid sequencing (Plasmidsaurus). Primer sequences are provided in Table S2.

To generate the corresponding chromosomal fusion strains, the verified pSG1186-parC-mKate2 or pSG1186-gyrA-mCherry plasmids were introduced into naturally competent *B. subtilis* 1012wt cells. For each transformation, frozen 1 mL aliquots of naturally competent *B. subtilis* 1012wt cells were thawed at 37 °C and diluted into 3 mL of LS medium (*32*). Cultures were incubated for 2 h at 37 °C with shaking at 250 rpm. A 1 mL aliquot of each culture was incubated with 10 µL of 0.1 M EGTA for 5 min at room temperature, before the addition of 1 µg of the corresponding plasmid. Cultures were incubated for an additional 2 h at 37 °C with shaking at 250 rpm. Cells were pelleted at 5,000 × g for 10 min; most of the supernatant was removed, and cells were resuspended in the remaining supernatant on the pellet and plated onto LB agar containing 5 µg/mL chloramphenicol. Plates were incubated for 48 h at 37 °C. Chloramphenicol-resistant colonies were screened for single-crossover recombination at the native *parC* locus by colony PCR using primers 13 and 15, or at the native *gyrA* locus using primers 13 and 14.

#### Selection and characterization of *E. coli* MG1655 *gyrA* D87G

To obtain an *E. coli* mutant with reduced ciprofloxacin susceptibility, an overnight culture of wild-type MG1655 was diluted 1:100 into fresh LB and incubated at 37 °C with shaking at 250 rpm, either without ciprofloxacin (untreated control) or containing 4 ng/mL ciprofloxacin (selection culture). Cultures were passaged daily for 15 days by 1:100 dilution into fresh LB with or without ciprofloxacin, respectively, and incubated under the same conditions. The ciprofloxacin concentration in the selection culture was increased stepwise from 4 ng/mL (days 1-3) to 8 ng/mL (days 4-6), 16 ng/mL (days 7-9), 32 ng/mL (days 10-12), and 64 ng/mL (days 13-15).

After the final passage, an aliquot of each culture was streaked onto LB agar containing 64 ng/mL ciprofloxacin, and the plates were incubated overnight at 37 °C. No colonies were observed on the control plate. Four individual colonies from the selection plate were inoculated into LB and grown overnight at 37 °C with shaking at 250 rpm, and aliquots of the resulting cultures were stored as glycerol stocks. The full-length *gyrA* and *parC* genes were amplified by PCR directly from the overnight cultures using primers 16 and 17, and primers 18 and 19, respectively. PCR products were purified using a spin column and sequenced. All four colonies carried the same *gyrA* D87G mutation and contained no sequence changes in *parC*. One *gyrA* D87G derivative was selected for all subsequent experiments. Primer sequences are provided in Table S2.

#### Minimum inhibitory concentration (MIC) determination

MICs of ciprofloxacin and D-Bn-cipro were determined by broth microdilution as described previously (*33*). Frozen stocks were streaked onto Mueller-Hinton agar (MHA) and incubated overnight at 37 °C. Five morphologically similar colonies were used to inoculate 6 mL of Mueller-Hinton broth (MHB) and cultured at 37 °C under the relevant strain-specific culture conditions until the culture turbidity reached or slightly exceeded that of a 0.5 McFarland standard. The turbidity of the cultures was then adjusted precisely to the turbidity of the 0.5 McFarland standard and diluted 1:100 in fresh MHB. For each strain, ciprofloxacin or D-Bn-cipro was prepared in MHB at 2x the final assay concentrations as a twofold dilution series. Diluted bacterial cultures (50 µL) were combined with 50 µL of the corresponding 2x compound solution in clear, sterile, flat-bottom 96-well plates (Corning). Growth-control wells contained 50 µL of bacterial suspension and 50 µL of MHB, and sterility-control wells contained 100 µL of MHB. Final tested concentration ranges were as follows: for *B.* subtilis, 1-512 ng/mL for both ciprofloxacin and D-Bn-cipro; for wild-type *E. coli* MG1655, 0.5-256 ng/mL ciprofloxacin and 8ng/mL-4 µg/mL D-Bn-cipro; for *E. coli gyrA* D87G, 8 ng/mL-4 µg/mL ciprofloxacin and 0.5-256 µg/mL D-Bn-cipro; for *S. aureus* USA300-TCH1516, 62.5 ng/mL-32 µg/mL for both compounds; and for *S. aureus* isolates 10-111 and 11-141, 0.25-128 µg/mL ciprofloxacin.

For *B. subtilis* or *E. coli*, plates were incubated at 37 °C with continuous shaking in a SpectraMax i3x plate reader (Molecular Devices), and OD600 was recorded over 18 h. *S. aureus* plates were incubated statically in a 37 °C incubator for 18 h. The MIC, defined as the lowest final compound concentration that prevents visible growth of bacteria, was determined by visual inspection. For *B. subtilis* and *E. coli*, visual MIC calls were confirmed using the corresponding OD600 growth curves. All MICs were tested in triplicate.

#### Fluorescence microscopy and colocalization analysis

Live cell imaging was performed without washing after probe addition. Samples were imaged on an Olympus IX71 inverted widefield fluorescence microscope with a 100x oil-immersion objective using cellSens software (Olympus). DFHBI and D-Bn-cipro fluorescence was acquired using 474 nm excitation, a 518 nm emission filter, and a 150 ms exposure at 5% illumination power. For samples containing propidium iodide, fluorescence was acquired using 550 nm excitation, a 565 nm emission filter, 100 ms exposure, and 5% illumination power. Unless otherwise indicated, cells were incubated with 5 µM D-Bn-cipro or DFHBI and 2.5 µg/mL of propidium iodide for 20 min at room temperature in the dark before microscopy. Samples were mounted on 1% S-base agarose pads, except where noted below. S-base medium contains 15 mM ammonium sulfate, 80 mM dipotassium phosphate, 44 mM monopotassium phosphate, 3.9 mM sodium citrate, 0.1 mM magnesium sulfate, and 2.8 mM glucose.

For *B. subtilis*, overnight cultures were diluted to an OD600 of 0.05 in fresh LB and grown to an OD600 of 0.2 at 37 °C with shaking at 250 rpm. Cells (200 µL) were pelleted, washed once with 1x S-base medium, and resuspended in 200 µL S-base medium before labeling as described above. For colocalization experiments, the *B. subtilis* strains expressing ParC-mKate2 or GyrA-mCherry were cultured and imaged following the procedures described above, except that propidium iodide was omitted. Cells were treated with 5 µM D-Bn-cipro, and 4 µL of cells were mounted on 1% S-base agarose pads, and mKate2 or mCherry fluorescence was acquired using 550 nm excitation, a 565 nm emission filter, and a 1s exposure at 5% illumination power.

For *S. pneumoniae* ATCC 49619, frozen stocks were prepared from cultures at an OD600 of 0.4 by addition of glycerol to a final concentration of 14%, followed by aliquoting in 50 µL volumes and storage at -80 °C. Frozen aliquots were diluted 1:100 into fresh TSB supplemented with 0.1% choline and cultured for 3 h. Cells (500 µL) were pelleted, washed once with fresh supplemented TSB, and resuspended in 200 µL of supplemented TSB before labeling and imaging as described above

For *S. aureus* RN1, overnight cultures were diluted 1:100 into fresh TSB and grown to an OD600 of 0.6. Cells (200 µL) were pelleted, washed once with fresh TSB, and resuspended in 200 µL TSB before labeling and imaging as described above.

For *E. coli*, overnight cultures were diluted to an OD600 of 0.05 in fresh LB and grown to an OD600 of 0.2. Cells (100 µL) were pelleted, washed once with 200 µL of LB, and resuspended in 200 µL of LB. Cells were labeled as described above, with 10 µg/mL PMB included during labeling. After incubation, cells were loaded into a CellASIC ONIX bacterial microfluidic plate (MilliporeSigma). Chambers were primed at 2 psi for 15 s, and cells were loaded at 4 psi for 30 s. Cells were imaged as described above.

For time-lapse imaging, *E. coli* MG1655 cells were grown in LB to an OD600 of 0.2. A 200 µL aliquot of cells was pelleted at 5,000 × g for 5 minutes and washed once with 200 µL of fresh LB media. Cells were resuspended in 200 µL of fresh LB media and were loaded into a CellASIC ONIX bacterial microfluidic plate using the loading conditions described above. LB containing 5 µM D-Bn-cipro and 10 µg/mL PMB was then introduced by perfusion approximately

5 min before the first image was acquired. Images were acquired at approximately 0, 3, 6, 9, and 15 min relative to the first image.

All images were analyzed in ImageJ. For colocalization analysis, fluorescence images were background-subtracted, and a region containing an adequate number of cells was selected in the brightfield image and applied identically to the corresponding fluorescence images. Cell masks were generated from the fluorescence images, and Pearson correlation coefficients were calculated using the Coloc 2 plugin from all cells in the field of view. Representative images were cropped, and brightness and contrast were adjusted uniformly within each experimental comparison. For *E. coli* time-lapse imaging, stage drift was corrected in ImageJ using the Linear Stack Alignment with SIFT plugin.

#### Flow cytometry general protocol

Flow cytometry experiments were performed using an Attune NxT flow cytometer (Life Technologies). D-Bn-cipro and DFHBI fluorescence was measured using 488 nm excitation and a 530/30 nm emission filter. Propidium iodide fluorescence was measured using 561 nm excitation and a 620/15 nm emission filter. A total of 30,000 events were collected per sample. Unless otherwise indicated, experiments were performed using three independent biological replicates, and propidium iodide was present at a final concentration of 2.5 µg/mL.

For *B. subtilis* labeling experiments, cultures at an OD600 of 0.2 were diluted by adding 2 µL of culture to 96 µL of 1x PBS containing propidium iodide. A 2 µL aliquot of a 50x solution in DMSO of either D-Bn-cipro or DFHBI was added to give the indicated final concentration. Samples were incubated for 20 min at room temperature in the dark before analysis.

For *E. coli* labeling experiments, 2 µL of culture at an OD600 of 0.2 was diluted in 94 µL of 1x PBS containing propidium iodide. A 2 µL of a 50x DMSO solution of D-Bn-cipro or DFHBI was added to give the final indicated concentration. Where indicated, 2 µL of PMB, PMBN, or SPR741 then was added from a 50x aqueous stock to a final concentration of 10 µg/mL. For samples without permeabilizer, 2 µL of water was added instead. The final sample volume was 100 µL for all conditions. Samples were incubated for 20 min at room temperature in the dark before analysis.

Data were analyzed using FlowJo. Bacterial populations were gated by forward scatter area (FSC-A) and side scatter area (SSC-A), followed by FSC-H versus FSC-A gating to exclude doublets. For standard *B. subtilis*, *E. coli*, and MRSA assays, PI-positive events were excluded using an unstained control to define the gate. Mean fluorescence intensity (MFI) was obtained from fluorescence-intensity histograms and plotted using GraphPad Prism.

#### Statistical analysis

Statistical analysis was performed using two-tailed unpaired *t*-tests in GraphPad Prism. Data are presented as mean ± SD, with the number of biological replicates indicated in each figure legend.

#### Outer membrane permeabilization assays

For outer membrane permeabilization optimization experiments, *E. coli* cells were treated with 5 µM D-Bn-cipro and 1, 2.5, 5, or 10 µg/mL PMB. PMBN and SPR741 were each tested at 10 µg/mL. For uptake time-course experiments, 20 µL of cells were suspended in 940 µL of 1x PBS containing propidium iodide. Cells were treated with 20 µL of a 50x D-Bn-cipro stock solution to a final concentration of 5 µM, followed by 20 µL of 50x PMB stock to a final concentration of 10 µg/mL. Fluorescence was measured at the indicated time points over 60 min. For each biological replicate, repeated measurements were acquired from the same sample over the time course.

#### Flow cytometry as a function of OD600

The relationship between probe fluorescence and culture density was determined by sampling growing *B. subtilis* and *E. coli* cultures over time. Overnight cultures were diluted to an OD600 of 0.05 in 3 mL of fresh LB and incubated at 37 °C with shaking at 250 rpm. *B. subtilis* and *E. coli* cultures were sampled over a total of 7.5 and 5.5 h, respectively. At each time point, OD600 was measured in triplicate, and the average value was used for analysis. Samples were prepared according to the standard *B. subtilis* or *E. coli* flow cytometry workflow, respectively, with 5 µM D-Bn-cipro or DFHBI. *E. coli* samples were treated with either 10 µg/mL PMB or water. MFI values were plotted as a function of the corresponding average OD600.

#### Flow cytometry concentration response experiments

D-Bn-cipro concentration response experiments were performed using *B. subtilis* and *E. coli* cultures at an OD600 of 0.2, prepared according to the standard flow cytometry workflow. *B. subtilis* samples were treated with DMSO or 0.05, 0.1, 0.5, 2.5, or 5 µM D-Bn-cipro. *E. coli* samples were treated with DMSO or 0.1, 0.5, 1, 2.5, or 5 µM D-Bn-cipro in the presence of 10 µg/mL PMB. Each concentration was tested using three independent biological replicates

#### Flow cytometry of heat-inactivated bacteria

Heat-inactivated and live-cell controls were prepared from *B. subtilis* and *E. coli* cultures at an OD600 of 0.2. For each culture, two 100 µL aliquots were transferred to separate tubes. One aliquot was retained at room temperature, whereas the other tube was incubated at 65 °C for 10 min for *B. subtilis* or 20 min for *E. coli*. *B. subtilis* samples were suspended in PBS and treated with 5 µM D-Bn-cipro, 5 µM DFHBI, or DMSO alone for 20 min at room temperature in the dark before analysis. *E. coli* samples were suspended in PBS and treated with DMSO, 5 µM DFHBI, or 5 µM D-Bn-cipro, each in the presence of 10 µg/mL PMB, for 20 min at room temperature before analysis.

#### Hoechst normalization analysis of *E. coli*

Co-incubation of cells with Hoechst 33342 and D-Bn-cipro produced fluorescent aggregates that interfered with analysis. Cells were therefore treated sequentially with Hoechst followed by D-Bn-cipro. Wild-type and *gyrA* D87G *E. coli* MG1655 cells (2 µL) were suspended in 98 µL of 1x PBS containing 5 µg/mL Hoechst 33342 and incubated for 30 min at room temperature in the dark. Cells were pelleted at 5,000 × g for 5 min; the supernatant was removed, and cells were resuspended in 96 µL fresh 1x PBS containing propidium iodide. A 2 µL aliquot of 50x D-Bn-cipro stock followed by 2 µL of 50x PMB stock were added to yield final concentrations of 5 µM and 10 µg/mL, respectively. Samples were incubated for 20 min at room temperature in the dark before flow cytometry analysis.

Hoechst fluorescence was measured using 405 nm excitation and a 440/50 nm emission filter. Fluorescence signals in the D-Bn-cipro, PI, and Hoechst 33342 channels were corrected for spectral spillover in FlowJo using a compensation matrix derived from single-color controls (Table S3). Following scatter, singlet, and PI-negative gating, cells were analyzed in consecutive 2000-unit bins of compensated Hoechst fluorescence. Within each bin, MFI values for D-Bn-cipro were calculated for each biological replicate and compared between strains.

#### Flow cytometry analysis of MRSA isolates

USA300-TCH1516 and clinical MRSA isolates 10-111 and 11-141 overnight cultures were diluted to an OD600 of 0.05 and grown to an OD600 of 0.2. Cells (2µL) were suspended in 96 µL of 1x PBS containing 2.5 µg/mL of propidium iodide and were treated with 2 µL of 50x D-Bn-cipro stock in DMSO to give a final D-Bn-cipro concentration of 5 µM. Samples were incubated for 20 min in the dark before flow cytometry analysis. The standard, FSC/SSC, doublet exclusion, and PI-negative gates were applied. Seven independent biological replicates were analyzed.

#### *In vitro* inhibition of *E. coli* DNA gyrase

Relaxed pUC19 DNA was prepared from supercoiled pUC19 using *E. coli* topoisomerase I (NEB) according to the manufacturer’s instructions. Seven reactions were assembled on ice, incubated at 37 °C for 30 min, and heat-inactivated at 65 °C for 20 min. Individual reactions were pooled and purified using a QIAquick PCR purification kit (Qiagen) and stored at 4 °C before use. Relaxation of pUC19 was confirmed by agarose-gel electrophoresis alongside untreated supercoiled pUC19.

DNA gyrase supercoiling assays were assembled on ice in a final volume of 30 µL containing 300 ng of relaxed pUC19 plasmid and 6 µL 5x assay buffer (TopoGEN). Ciprofloxacin or D-Bn-cipro was added at a final concentration of 0.1-100 µM. All assay reactions, including the no inhibitor control, contained 2% (v/v) DMSO to match the vehicle concentration across conditions. Reactions were initiated by addition of 1 U *E. coli* DNA gyrase (TopoGEN), incubated at 37 °C for 1 h, and quenched with 10 mM EDTA and 1% SDS.

Reaction products were resolved on a 1.2% agarose gel in 1x TAE buffer at 90 V for 90 min. Gels were stained with 1x SYBR Safe (ThermoFisher) for 30 min, washed twice with water, and imaged using a GelDoc system (Bio-Rad). Band intensities for supercoiled and relaxed DNA were quantified using ImageJ. For each reaction, percent supercoiled DNA (%SC) was calculated as $100 \times [I_{SC}/(I_{SC} + I_R)]$, where $I_{SC}$ and $I_R$ are the integrated intensities of supercoiled and relaxed DNA bands, respectively. %SC values were plotted against log-transformed inhibitor concentration and fit in GraphPad Prism using a four-parameter variable-slope model. Each drug concentration was tested once; fit-derived $IC_{50}$ values are therefore descriptive estimates from a single experiment.

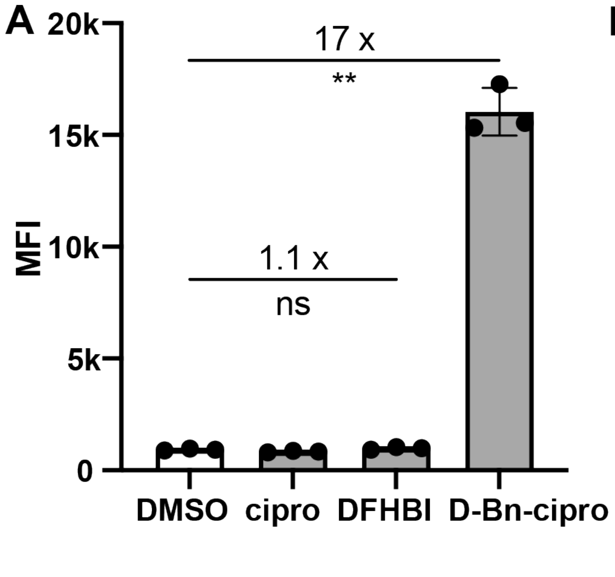


**Fig. S1. Fluorescence turn-on and concentration response of D-Bn-cipro in *B. subtilis*.**

**(A)** Mean fluorescence intensity (MFI) values of three independent biological replicates corresponding to the representative flow cytometry histograms in Fig. 1A. *B. subtilis* 1012wt cells were incubated for 20 min with DMSO, 5 µM ciprofloxacin, 5 µM DFHBI, or 5 µM D-Bn-cipro. **(B)** MFI values of *B. subtilis* 1012wt after a 20 min incubation at room temperature with DMSO or varying concentrations of D-Bn-cipro. At least 30,000 events were collected per sample. Bars and error bars represent the mean ± SD, and symbols represent individual biological replicates ($n = 3$). Statistical significance was assessed using a two-tailed unpaired *t*-test; ns $P > 0.05$; * $P \leq 0.05$; ** $P \leq 0.01$.

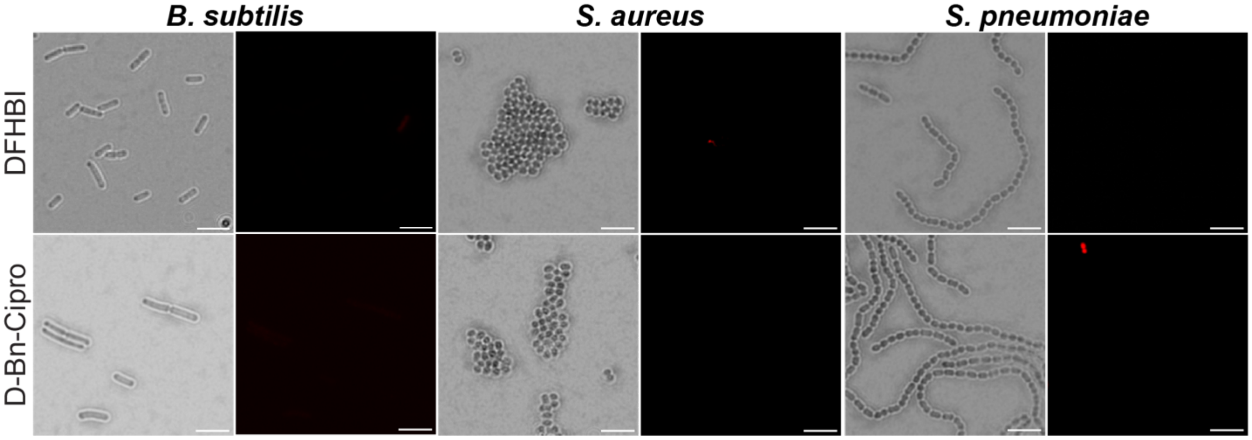


**Fig. S2. Propidium iodide channels from the microscopy acquisition shown in Fig. 1B.**

Brightfield (left) and corresponding PI-channel (right) views of the same microscopy fields shown in Fig. 1B for *B. subtilis* 1012wt, *S. aureus* RN1, and *S. pneumoniae* ACTC 49619. PI fluorescence was acquired at 550/565 nm excitation/emission and is displayed in red. Scale bars, 5 µm.

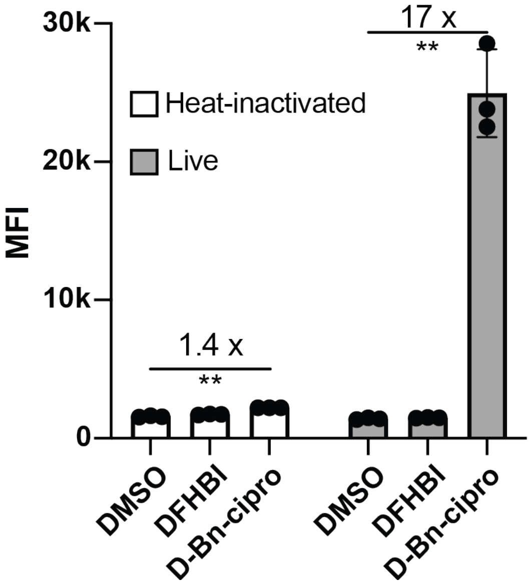


**Fig. S3. Effect of heat-inactivation on D-Bn-cipro fluorescence in *B. subtilis*.**

MFI values of heat-inactivated (white) and live (gray) cells after treatment with DMSO, 5 µM DFHBI, or 5 µM D-Bn-cipro. At least 30,000 events were collected per sample. Bars and error bars represent the mean ± SD, and symbols represent individual biological replicates ($n = 3$). Statistical significance was assessed using a two-tailed unpaired *t*-test; ** $P \leq 0.01$.

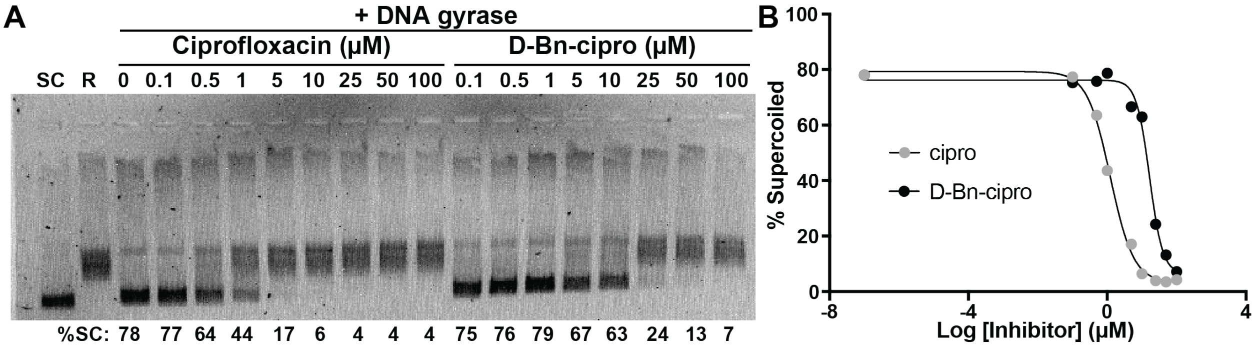


**Fig. S4. Inhibition of *E. coli* DNA gyrase supercoiling activity by ciprofloxacin and D-Bn-cipro.**

**(A)** Representative agarose gel of *E. coli* DNA gyrase-mediated supercoiling of 300 ng relaxed pUC19 DNA in reactions containing ciprofloxacin or D-Bn-cipro at the indicated concentrations. The two leftmost lanes are supercoiled pUC19 (SC) and relaxed pUC19 (R) reference controls, and the 0 µM lane contains relaxed DNA and gyrase without inhibitor. Values below each reaction lane are % of supercoiled DNA. **(B)** Inhibitor concentration response curves for DNA gyrase supercoiling. Percent supercoiled (%SC) values from A are plotted against log-transformed inhibitor concentration. Gray symbols and curve, ciprofloxacin; black symbols and curve, D-Bn-cipro. Curves are four-parameter variable-slope fits.

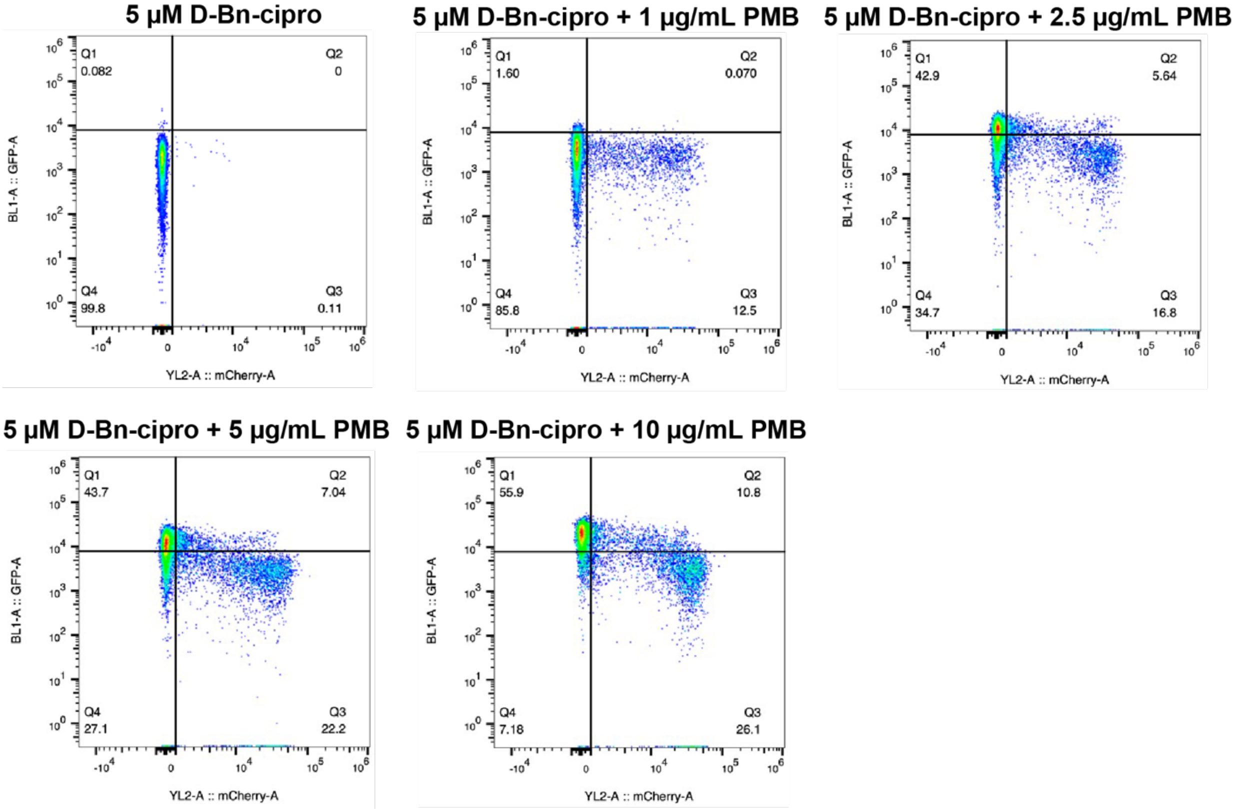


**Fig. S5. Effect of PMB on cell viability and propidium iodide gating in *E. coli*.**

Representative two-parameter flow cytometry density plots of cells treated for 20 min with 5 µM D-Bn-cipro and varying concentrations of PMB. All samples contained 2.5 µg/mL PI, and 30,000 events were acquired per sample. Plots show D-Bn-cipro fluorescence (y-axis) as a function of propidium iodide (PI) fluorescence (x-axis). The vertical threshold separates PI-negative events in the left-hand quadrants (Q1 and Q4) from PI-positive, membrane-compromised events in the right-hand quadrants (Q2 and Q3). The increasing proportion of events in the right-hand quadrants with increasing PMB concentrations shows the accompanying increase in PI-positive events. The horizontal threshold is displayed to visualize the distribution of D-Bn-cipro fluorescence and was not used as an exclusion criterion. Values within quadrants indicated the percentage of gated events in that quadrant. PI-positive events (Q3 and Q3) were gated out and excluded from D-Bn-cipro MFI analysis in all standard *E. coli* flow cytometry experiments.

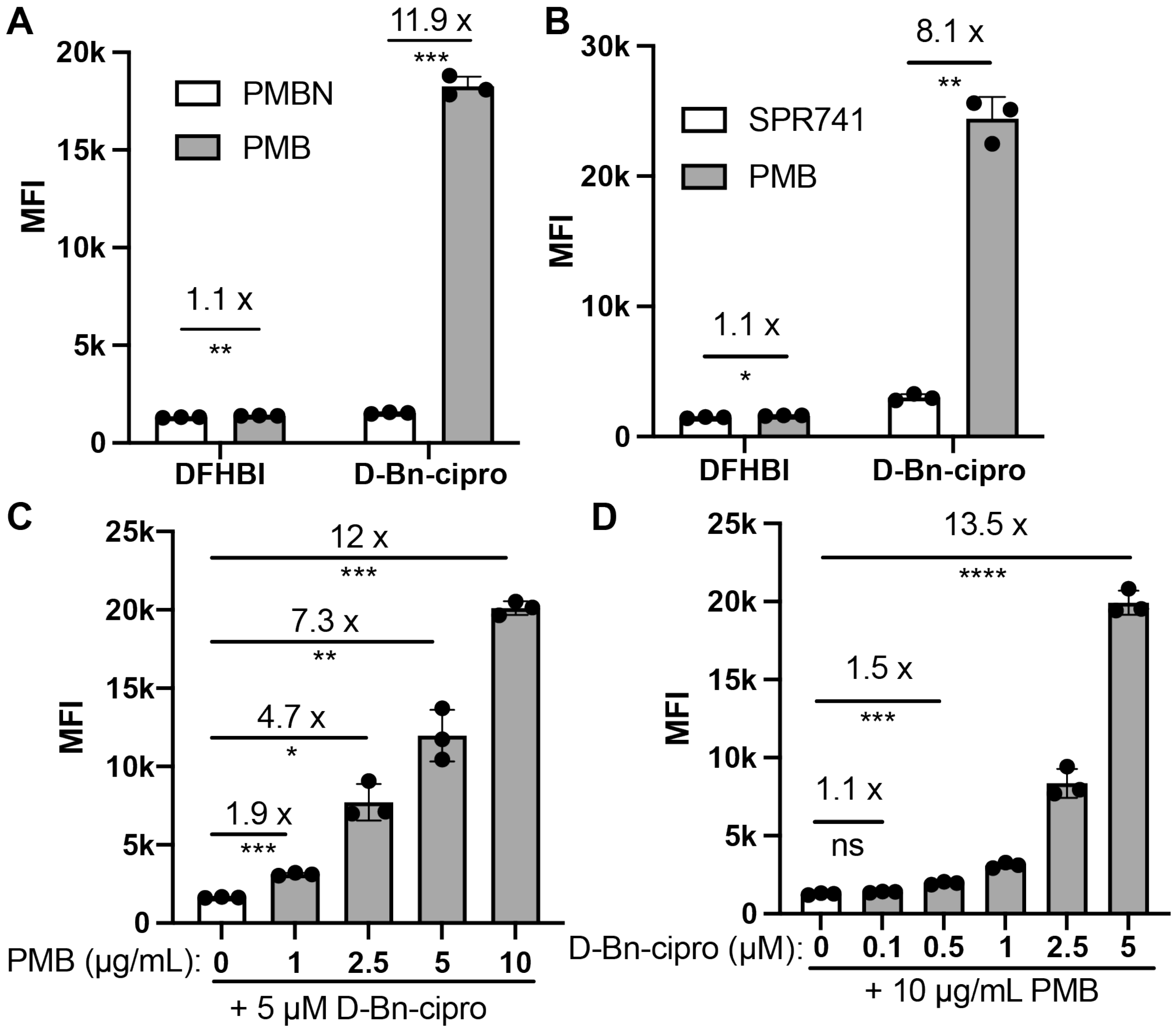


**Fig. S6. Assessment of different outer membrane permeabilizers and treatment condition optimization in *E. coli* MG1655.**

**(A)** MFI values after 20 min of incubation with 5 µM DFHBI or 5 µM D-Bn-cipro in the presence of 10 µg/mL PMBN (white) or PMB (gray). **(B)** Corresponding comparison of 10 µg/mL SPR741 (white) or PMB (gray). **(C)** Effect of PMB titration on cellular fluorescence of 5 µM D-Bn-cipro. **(D)** Effect of D-Bn-cipro titration on cellular fluorescence in the presence of 10 µg/mL PMB. All samples were incubated for 20 min at room temperature before flow cytometry analysis. PI-positive events were excluded, and 30,000 events were collected per sample. Bars and error bars show mean ± SD; points show independent biological replicates ($n = 3$). Numbers above brackets indicate fold changes. Brackets identify pairs tested by two-sided unpaired *t*-test; ns $P > 0.05$; * $P \leq 0.05$; ** $P \leq 0.01$; *** $P \leq 0.001$; **** $P \leq 0.0001$.

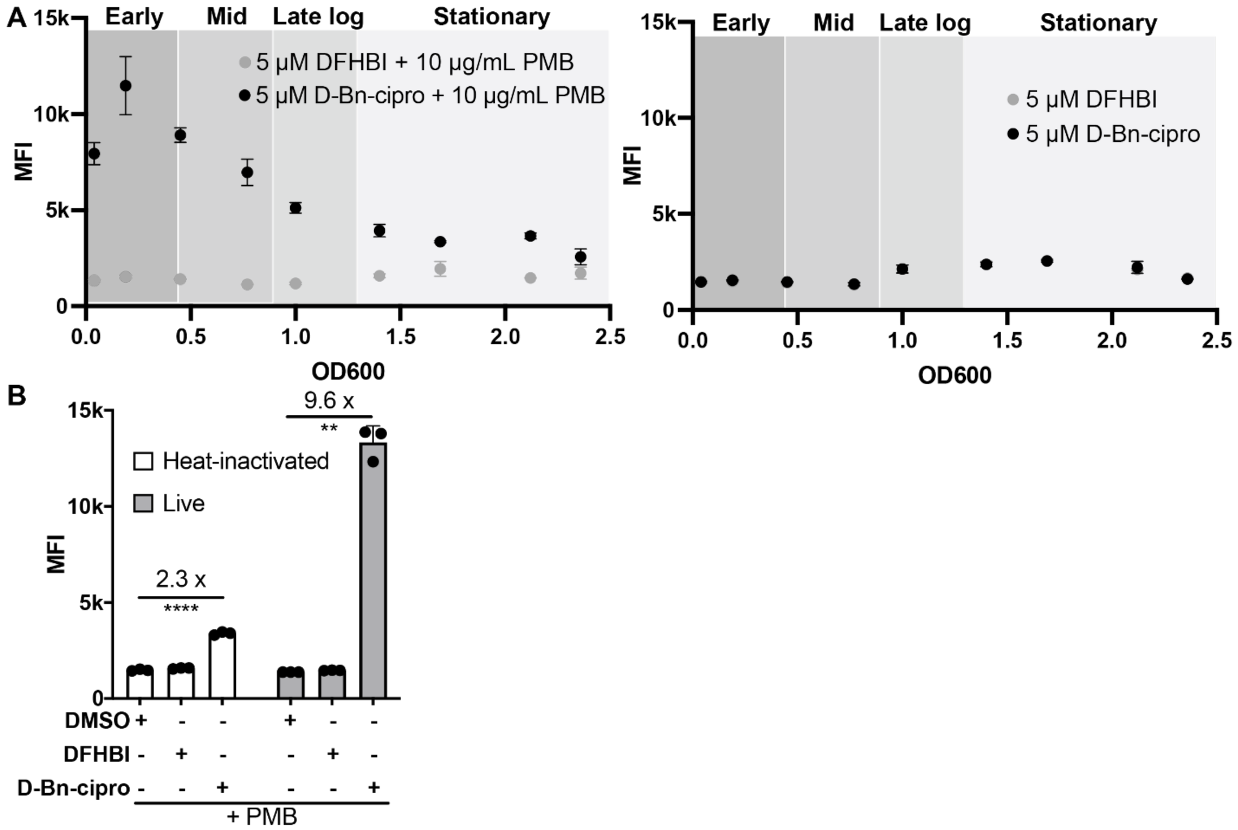


**Fig. S7. Growth-phase dependence and heat-inactivation response of D-Bn-cipro fluorescence in *E. coli*.**

**(A)** MFI values as a function of OD600 for wild-type *E. coli* MG1655 cultures after 20 min treatment with 5 µM DFHBI or 5 µM D-Bn-cipro, in the presence (left) or absence (right) of 10 µg/mL PMB. Shaded regions indicate the stated growth phases. Symbols and error bars show mean ± SD of three independent biological replicates; 30,000 events were acquired per sample. **(B)** MFI values of heat-inactivated (white) and live cells (gray) treated with DMSO, 5 µM DFHBI, or 5 µM D-Bn-Cip. All samples contained 10 µg/mL PMB. Bars and error bars show mean ± SD for individual biological replicates ($n = 3$). Brackets identify comparisons tested by two-sided unpaired *t*-test; ** $P \leq 0.01$; **** $P \leq 0.0001$

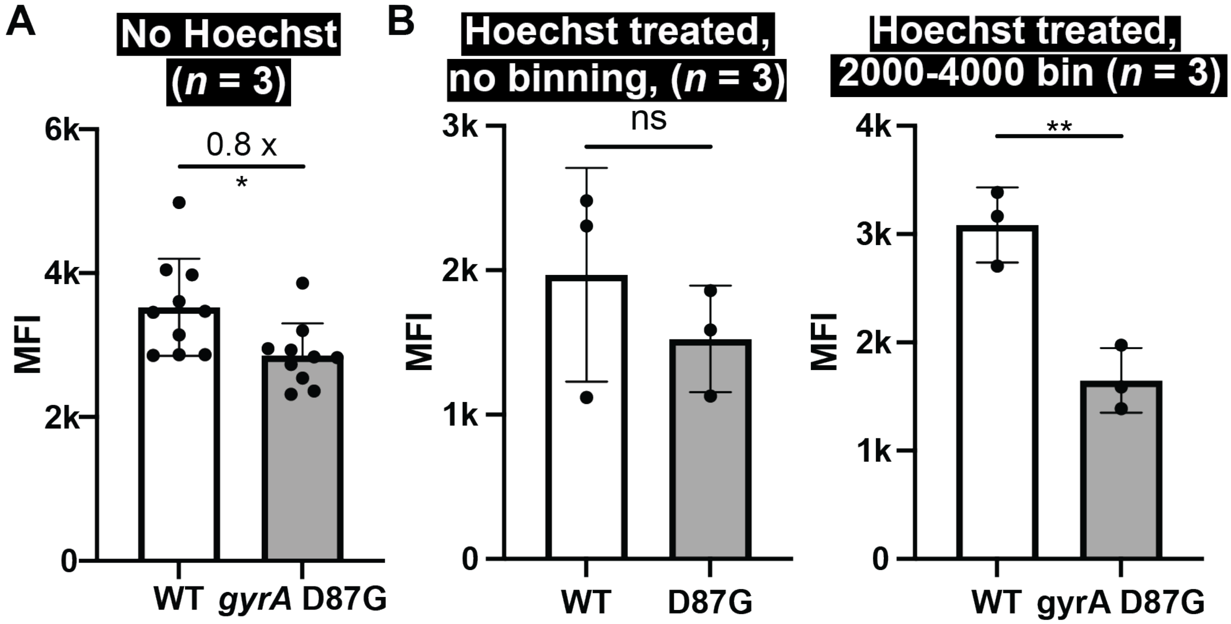


**Fig. S8. Flow cytometry analysis of D-Bn-cipro fluorescence in wild-type and *gyrA* D87G *E. coli*.**

**(A)** MFI values of D-Bn-cipro in wild-type (white) and *gyrA* D87G mutant (gray) *E. coli* MG1655 after 20 min of incubation with 5 µM D-Bn-cipro and 10 µg/mL PMB. Cells were analyzed without Hoechst staining using 10 biological replicates. **(B)** MFI values of D-Bn-cipro fluorescence in the same strains as A after staining with Hoechst 33342, followed by treatment with 5 µM D-Bn-cipro and 10 µg/mL PMB. The left plot shows D-Bn-cipro MFI for the whole population without binning by Hoechst fluorescence intensity; the right plot shows D-Bn-cipro MFI values calculated from the same three biological replicates within the 2,000-4,000 Hoechst fluorescence bin. At least 30,000 events were acquired per sample. Bars and error bars show mean ± SD. Brackets identify two-tailed unpaired *t*-tests: ns $P > 0.05$; * $P \leq 0.05$; ** $P \leq 0.01$.

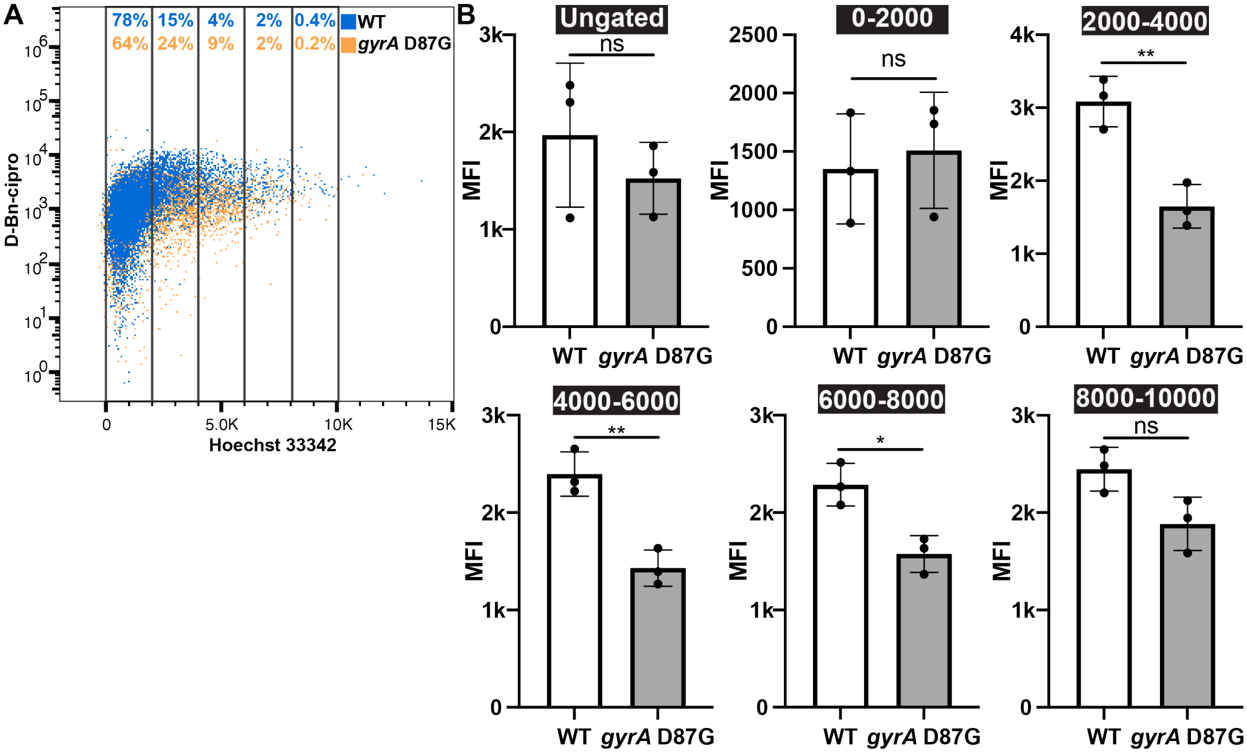


**Fig. S9. Hoechst-fluorescence binned analysis of D-Bn-cipro signal in wild-type and *gyrA* D87G *E. coli* MG1655.**

**(A)** Representative flow cytometry overlay of D-Bn-cipro and Hoechst 33342 fluorescence in wild-type (blue) and *gyrA* D87G (orange) *E. coli* MG1655. Cells were stained with 5 µg/mL Hoechst 33342, followed by treatment with 5 µM D-Bn-cipro and 10 µg/mL PMB. Vertical lines define consecutive 2,000-unit Hoechst fluorescence bins. Percentages indicate the proportion of cells from each strain within the corresponding bin. **(B)** MFI values for D-Bn-cipro in wild-type (white) and *gyrA* D87G (gray) *E. coli* from three biological replicates. The ungated plot is for the full population after standard scatter, singlet, and PI-negative gating; the remaining plots are for the population binned into consecutive 2,000-unit Hoechst fluorescence bins (0-2,000, 2,000-4,000, 4,000-6,000, 6,000-8,000, and 8,000-10,000). Points represent three independent biological replicates; bars and error bars show mean ± SD. At least 30,000 events were acquired per sample. Brackets identify two-tailed unpaired *t*-tests: ns $P > 0.05$; * $P \leq 0.05$; ** $P \leq 0.01$.

**Table S1. Bacterial strains used in this study**

| Species | Strain | Genotype | Description | Source |
| --- | --- | --- | --- | --- |
| *B. subtilis* | 1012wt | Wild type | Wild type strain | MoBiTec, Germany |
| *B. subtilis* | 1012 ParC-mKate2 | 1012 *parC-mKate2* (*cat*) | Chromosomal C-terminal ParC-mKate2 fusion, $Cm^R$ | This study |
| *B. subtilis* | 1012 GyrA-mCherry | 1012 *gyrA-mCherry* (*cat*) | Chromosomal C-terminal GyrA-mCherry fusion, $Cm^R$ | This study |
| *S. pneumoniae* | ATCC 49619 | Wild type | Wild type strain used for fluorescence microscopy | American Type Culture Collection (ATCC) |
| *S. aureus* | RN1 | N/A | Wild type MSSA strain used for fluorescence microscopy | BEI Resources, NIAID, NIH (NR-45904) |
| *S. aureus* | USA300-TCH1516 | N/A | Reference MRSA strain; ciprofloxacin susceptible | American Type Culture Collection (ATCC) |
| *S. aureus* | 10-111 | *gyrA* S84L; *parC* S80Y | Clinical isolate; ciprofloxacin resistant | This study |
| *S. aureus* | 11-141 | *gyrA* S84L; *parC* S80Y, E84G | Clinical isolate; ciprofloxacin resistant | This study |
| *E. coli* | MG1655 | Wild type | Wild type strain | Laboratory Stock |
| *E. coli* | MG1655 *gyrA* D87G | *gyrA* D87G | Ciprofloxacin selected derivative of MG1655; reduced ciprofloxacin susceptibility | This study |

**Table S2. Primers used in this study.**

| No. | Sequence (5’–3’) | Purpose |
| --- | --- | --- |
| 1 | GCCACCGTCGTAATGCTAAGGGAAC<br>TGAA | Amplification of the 3’-terminal 222 bp of *parC* from *B. subtilis* 1012wt by colony PCR for Gibson assembly, pairs with primer 2 |
| 2 | GCTACCACCTGAACCACCTTGTTCT<br>GTATGAAGGCGCC | Amplification of the 3’-terminal 222 bp of *parC* from *B. subtilis* 1012wt by colony PCR and addition of GGSGGS linker for Gibson assembly, pairs with primer 1 |
| 3 | TGGTTCAGGTGGTAGCATGGTGAGC<br>GAGCTGATTAAG | Amplification of *mKate2* for Gibson assembly, pairs with primer 4 |
| 4 | GGATCTTTATCTGTGCCCCAGTTTGC | Amplification of *mKate2* for Gibson assembly, pairs with primer 3 |
| 5 | CATTACGACGGTGGCGAATTCGATA<br>TCA | Amplification of pSG1186 backbone for Gibson assembly with *parC* and *mKate2*, pairs with primer 6 |
| 6 | GGGCACAGATAAAGATCCACTAGTT<br>CTAGAGCGG | Amplification of pSG1186 backbone for Gibson assembly with *parC* and *mKate2*, pairs with primer 5 |
| 7 | TCGCCACCAACAACGGCCAACTAGT<br>AGCA | Amplification of the 3’-terminal 228 bp of *gyrA* from *B. subtilis* 1012wt by colony PCR for Gibson assembly, pairs with primer 8 |
| 8 | GCTACCACCTGAACCACCCACTTCT<br>TCTTGTTCTTCTTCATTCTC | Amplification of the 3’-terminal 228 bp of *gyrA* from *B. subtilis* 1012wt by colony PCR and addition of GGSGGS linker for Gibson assembly, pairs with primer 7 |
| 9 | TGGGTGGTTCAGGTGGTAGCATGGT<br>GAGCAAGGGCG | Amplification of *mCherry* for Gibson assembly, pairs with primer 10 |
| 10 | GGATCTTTACTTGTACAGCTCGTCC<br>ATGC | Amplification of *mCherry* for Gibson assembly, pairs with primer 9 |
| 11 | AGCTGTACAAGTAAAGATCCACTAG<br>TTCTAGAGCGG | Amplification of pSG1186 backbone for Gibson assembly with *gyrA* and *mCherry*, pairs with primer 12 |
| 12 | TTGGCCGTTGTTGGTGGCGAATTC<br>GATATCA | Amplification of pSG1186 backbone for Gibson assembly with *gyrA* and *mCherry*, pairs with primer 11 |
| 13 | GGTAACGCCAGGGTTTTC | Colony PCR screening of integration at the native *parC* and *gyrA* loci of *B. subtilis*, paired with primers 14 and 15 |

| | | |
| --- | --- | --- |
| 14 | GCGATGCCTGCAATACCT | Colony PCR screening of integration at the native *gyrA* loci of *B. subtilis*, binds upstream of *gyrA*, paired with primer 13 |
| 15 | GTGTGACGACGTTAATGGGAG | Colony PCR screening of integration at the native *parC* loci of *B. subtilis*, binds upstream of *parC*, paired with primer 13 |
| 16 | CGAGTATATCAGGCATTGGAT | Amplification of *E. coli gyrA* by colony PCR for sequencing, pairs with primer 17 |
| 17 | CCAGACTTTGCAGCCTG | Amplification of *E. coli gyrA* by colony PCR for sequencing, pairs with primer 16 |
| 18 | CGCTATTCACGTTGATCTCC | Amplification of *E. coli parC* by colony PCR for sequencing, pairs with primer 19 |
| 19 | GGTTGAATACGCTGCCG | Amplification of *E. coli parC* by colony PCR for sequencing, pairs with primer 18 |

**Table S3. Flow cytometry compensation matrix for the Hoechst binning experiments.**

The Matrix was calculated in FlowJo using single-color controls and unstained cells. Values are spillover coefficients expressed as percentages with rows identifying the source fluorophore and columns identifying the receiving detector. FL1-A (FITC-A), FL2-A (PerCP-Cy5.5-A), and FL5-A (BV421-A) correspond to the channels used to detect D-Bn-cipro, propidium iodide, and Hoechst 33342, respectively.

| | FL1-A :: FITC-A | FL2-A :: PerCP-Cy5.5-A | FL5-A :: BV421-A |
| --- | --- | --- | --- |
| FL1-A :: FITC-A | 100 | 16.5 | 1.7 |
| FL2-A :: PerCP-Cy5.5-A | 1.0 | 100 | 0.0 |
| FL5-A :: BV421-A | 0.6 | -0.3 | 100 |

**Movie S1. Time-lapse fluorescence microscopy of D-Bn-cipro labeling in *E. coli* MG1655**

Cells in a CellASIC microfluidic plate were perfused with LB containing 5 µM of D-Bn-cipro and 10 µg/mL of PMB, approximately 5 min before acquisition of the first image. D-Bn-cipro fluorescence was acquired at 474/518 nm exc/em. The movie shows the appearance of intracellular fluorescence puncta over time. Elapsed time is shown relative to the first frame and rounded to the nearest minute. Lateral stage drift was corrected in ImageJ with Linear Stack Alignment with SIFT. Brightness and contrast were adjusted uniformly across frames, and no background subtraction was applied. The movie is displayed at 0.5 frames $s^{-1}$. Scale bar, 5 µm.

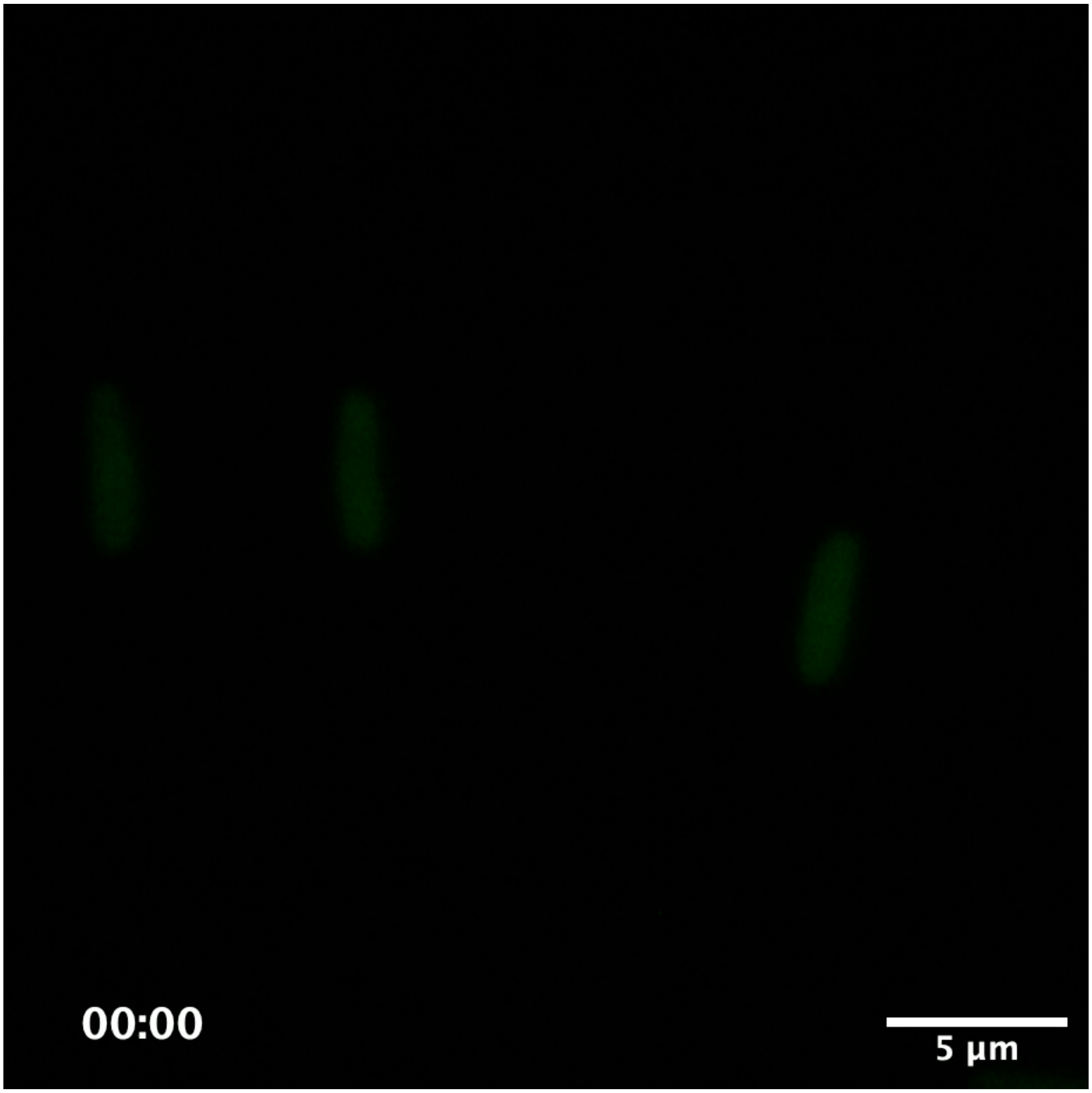
